# Adenine is Not Adequate for Anticodon First Position of tRNAs in the Ribosome

**DOI:** 10.64898/2026.12.01.770650

**Authors:** Miki Wada, Koichi Ito

**Author notes:** Corresponding author: Miki Wada.

## Abstract

Codon decoding is a strictly defined process in translation to decode mRNA information with adaptor tRNAs in the ribosome. However, in the strict process, wobble base pairs entail a degree of ambiguity. To clarify the wobble usage regarding to inosine at position 34 of tRNAs, first base of anticodons, extent of inosine ratio of each tRNAs are studied for functional tRNAs from the ribosome in S. cerevisiae. Almost all position 34 adenines of tRNAs were edited to inosines, and no adenine was utilized at position 34 of tRNAs. Adenines in the position are all inosine-tRNA precursors. In the analysis process of reverse transcription, several methylation modifications were also sensed. Based on the results and the essences of a lot of compiled studies, molecular mechanism of decoding is discussed to renew our understanding. Rather irregular use of one inosine-adenine pairing might be a remnant for regulatory reason.

## Introduction

What is the wobble in codon decoding? In decoding, codon third base and anticodon first base of tRNA pairing is allowed non-Watson-Crick pairing. This is firstly proposed by Crick to explain codon-anticodon pairings, when inosine was found identified at first base of a tRNA anticodon [1][2][3]. Following studies elucidated a lot of information, however, what extent inosine was used in the decoding is not clearly mentioned to the textbook level, and still it is described that inosine can be pair with uracil, cytosine, and adenine at the wobble position. Numbers of wobble inosine containing tRNA repertoires are reported for organisms, seven for *Saccharomyces cerevisiae*, eight for *Schizosaccharomyces pombe* and human, and only one for *Escherichia coli* [4][5]. It should be mentioned that historically inosine (I) is used with RNA base names of adenine (A), cytosine (C), guanine (G), and uracil (U), however, it is hypoxanthine as a base and inosine is a nucleoside name. For ease of search, inosine (I) is used as is, and anticodon-inosine containing tRNA is refer to i-tRNA. Inosine is encoded as adenine in the tRNA genes, and after transcription, edited to inosine by Tad2/Tad3 enzyme complex (ADAT2/ADAT3 in human) [6][7]. As ADAT3 mutations were identified as a cause of intellectual disability in human, the enzymes have been studied from the medical side [8][9]. In our point of view, one of left clarified is what extent i-tRNAs are used for decoding. Whether the adenines before editing are used for decoding or not. Although the question might appear to be solved in certain level [10][11], knowledge obtained in earlier tRNA studies have not seem to be well connected to knowledge in genome era. Thus, inosine to adenine ratio is worth to solve to understand codon recognition nature under wealth of information, such as, genome studies [12][13] and 3D structural studies [14][15][16], again. To distinguish the adenine to inosine reaction from the other modifications of tRNAs, tRNA “editing” has been used for the reaction [17]. The editing by Tad2/Tad3 is oxidative deamination which changes functional group of first base of anticodon, which is A34 (position 34 of tRNAs), to change codon recognition feature of the tRNAs [18]. Whether original adenine containing tRNA is used for the decoding appears to be a key to answer the question.

In this study, functional tRNAs were prepared from the ribosomes of *S. cerevisiae* and each i-tRNA ratio was analyzed. The result showed that, in the ribosome, almost 100% i-tRNAs were used and original A34 containing tRNAs were shown to be the precursors. Taking the result and reported references together, the wobble is strongly indicated to be limited-wobble of certain combination of codon-anticodon interaction in the ribosome, with underlining molecular mechanism.

## Results

### i-tRNA usage in functional mode

To investigate i-tRNAs usage in codon-anticodon pairing in functional mode, the ratio of derivative i-tRNAs and original transcripts of adenine containing tRNAs (refer to A-tRNA only in this article) are studied, taken from the ribosome in *S. cerevisiae* (Fig. 1A). Given that tRNAs undergo complex maturation processes, such as 3’end CCA addition, aminoacylation, various base modifications and necessary editing [19,20], it is thought important to study mature functional tRNAs. For the purpose, a ribosomal fraction was prepared from *S. cerevisiae* lysate via ultracentrifugation through sucrose cushion [21], and small RNAs were purified from the ribosome fraction (Fig. 1B). The prepared ribosomal fraction was visualized by SDS-PAGE via CBB staining (Fig. 1C). As a control, total RNA was purified from lysate, and small RNA was purified from the RNA without obtaining ribosomal fraction. The small RNAs were prepared from total RNA of WT strain (BY4727) and editing deficient *tad3* strain. Analysis of the purified small RNAs by denaturing SDS-PAGE (7M urea) revealed that tRNAs were shown to be predominant (Fig. 1D).

**Figure 1.**
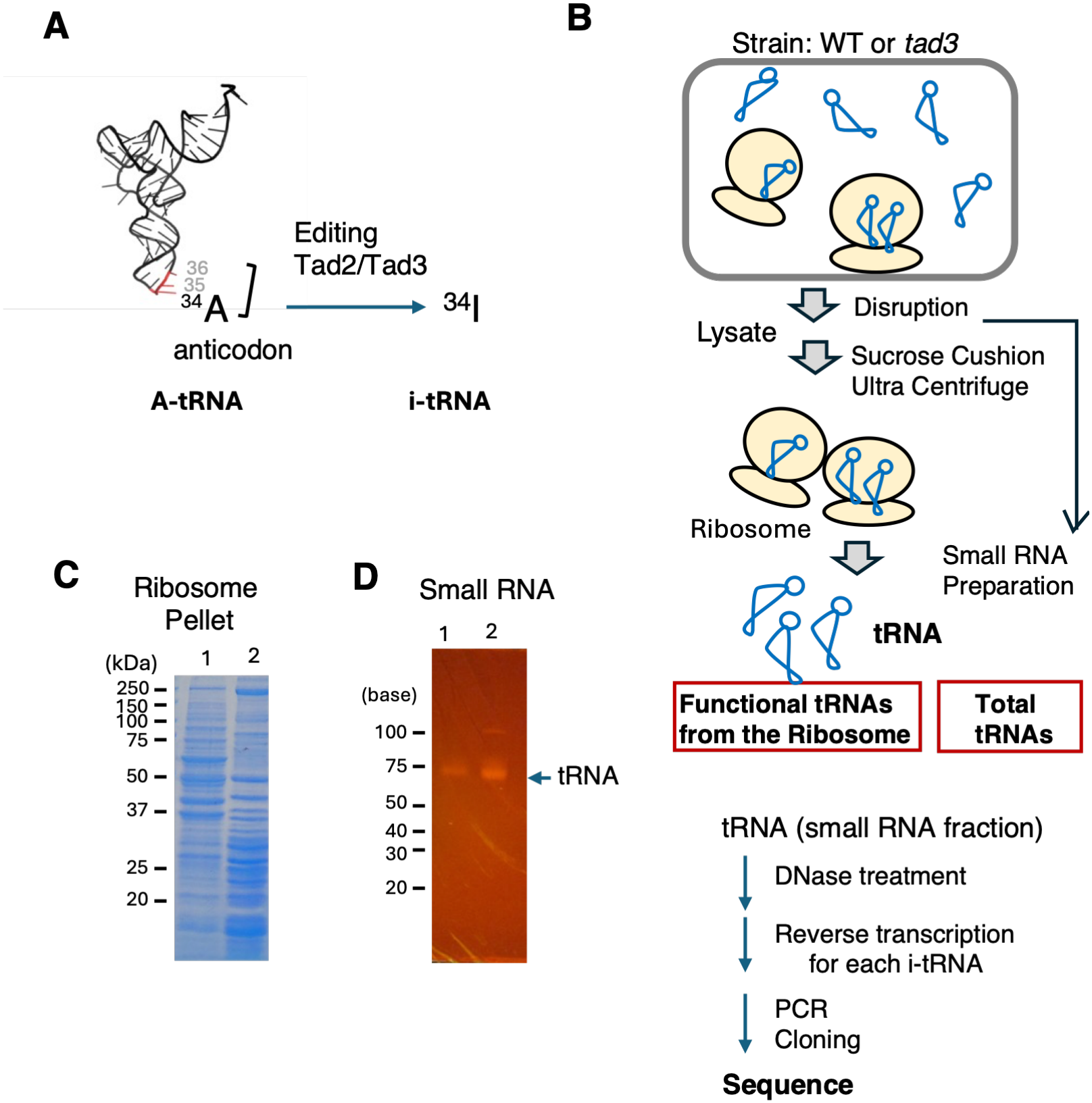
**A.** tRNA anticodon editing by Tad2/Tad3 to produce i-tRNAs. **B**. Schematic diagram of the workflow from the preparation of functional tRNA to sequencing. Cells were disrupted to make lysates. The supernatant of the lysate was applied for ultracentrifugation through sucrose cushion to obtain ribosome fraction as pellet. The pellet was solved with buffer, treated with DNase and applied for small RNA purification kit. For controls (right side arrow), RNAs were prepared from cells, and treated with small RNA purification kit. The small RNA samples were reverse transcribed with each i-tRNA specific primer, and PCR amplified with appropriate primer sets. The PCR amplified fragments were cloned to vector and applied to sequencing. **C**. SDS-PAGE analysis of lysate and ribosomal fraction. lane1: lysate, lane2: ribosome fraction. **D**. Prepared tRNAs. Lane1: wt control, lane2 *tad3* control.

For the detection of inosine, reverse transcription-based sequencing was used. The method was shown to be effective to distinguish inosine that is read as guanine (G) from adenine (A) in standard sequencing [6]. The method had already been experienced in our hands in previous report [17]. From the obtained small RNA samples, tRNAs were reverse-transcribed using each of seven i-tRNA specific primers, amplified by PCR, cloned into vectors and sequenced (Fig. 1B). The clones were obtained by at least four independent experiments from the reverse transcription to guarantee clones’ independency. Figure 2A shows drawing of RNA-RNA base pairing in reverse transcription for comparison with the decoding (image created from PDB:6B19) [22]. In the method, adenine and edited inosine are read as A and G, respectively (Fig. 2B). Crucially, in this approach, I reacts similarly with G. Both are complementary to C (Fig. 2B). Fig. 2C shows the seven A-tRNAs that can be converted to i-tRNAs by editing, and our data window defined by our cloning system (Fig. 2C).

**Figure 2.**
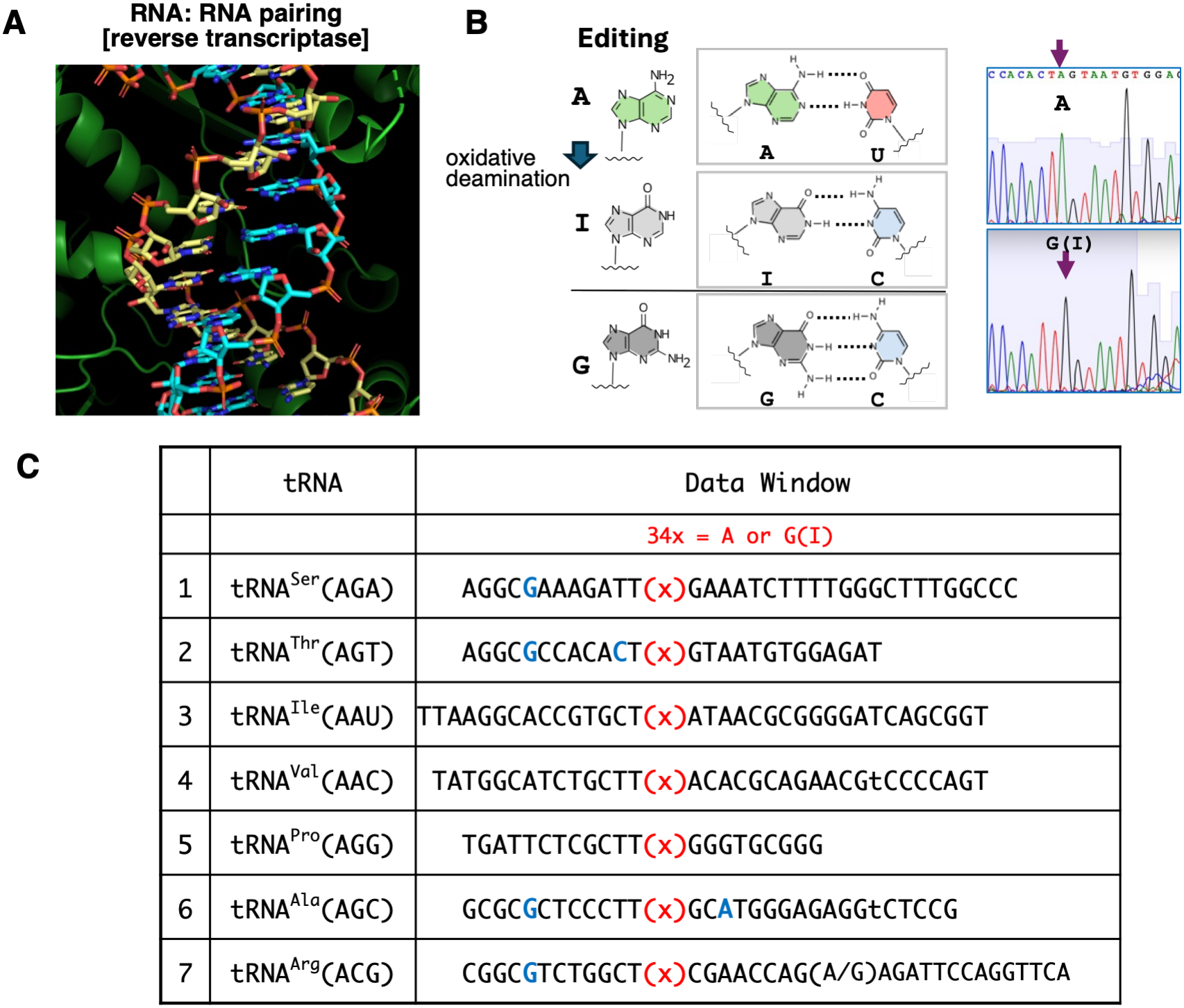
**A.**Schematic drawing of RNA-RNA paring within reverse transcriptase (drown from PDB 6B19). RNA chains: cyan and yellow with colors by element. The structural model was created using PyMOL software. **B**. RNA base structure involved in A-to-I editing. Oxidative deamination introduces a carbonyl group into the base, enabling it to pair with C, much like G does. An example of an A-to-G base change observed during sequencing is shown on the right. **C**. The seven tRNA repertoires that can be converted to i-tRNAs, along with the target regions (data windows) for sequence analysis based on the cloning strategy. The position 34 (1^st^ anticodon position) is denoted as (x). The blue letters are bases sensed their methylation by the same analysis method described later.

### Inosine ratio of each i-tRNA

The sequences of seven A/i-tRNA repertoires were analyzed, and G ratio at position 34 were calculated as I ratio among each study of 30 clones (Fig. 3A). Total tRNAs thought to include precursor tRNAs in various maturation steps were also studied as controls. In the functional tRNAs derived from the ribosome, six tRNA repertoires showed 100% G indicated I at position 34. It clearly demonstrates that A is not used at position 34 in any of the six tRNA repertoires, labeled in 1 to 6 in Fig, 3A. The A-tRNA repertoires have been proved to be the precursors for corresponding i-tRNAs to be edited to I, but not mature functional tRNAs. Only in tRNA^Arg^(ACG), A exists in two out of 30 clones, however, it is difficult to judge it reflect the usage truly or not. The tRNA^Arg^(ACG) is a little irregular in the codon-anticodon pairing, so it is considered in discussion. Even in the control total tRNA, the three tRNA repertories, tRNA^Ser^(AGA), tRNA^Thr(^AGU) and tRNA^Ala^(AGC) were nearly 100% edited to I (Fig. 3A total tRNA column). The A-tRNAs would be edited in early stage of maturation. Only tRNA^Arg^(ACG) exhibited I content of 47%, which may have any reason slow to be edited. Since wobble position A is edited to I by Tad2/Tad3 complex, *tad3* mutant strain was used another control. The *tad3* mutant strain exhibits reduced activity but grows normally under standard experimental condition [17][23]. In the *tad3* strain, the four tRNA repertoires showed very low I content from 3% to 13% (Fig. 3A, rightmost column). The differences in the I ratios between control tRNAs and *tad3* control tRNAs are remarkable. However, the *tad3* strain growth is not defected in the experimental condition, edited i-tRNAs should be incorporated to the ribosome without delay. The data confirmed that Tad3 involved in the editing of at least four examined i-tRNA repertories, not only tRNA^Arg^(ACG) previously studied. Although Tad3 is not reported to be the catalytic subunit of Tad2/Tad3 complex, the i-tRNAs were shown to rely on Tad3 and inevitably on the Tad2/Tad3 complex. This is consistent with ADAT2/ADAT3 complex enzyme reaction in human report [11]. Slow editing of tRNA^Arg^(ACG) might be due to suitability as substrate for the Tad2/Tad3 complex, or it might be related to two deviated genes of tRNA^Arg^(ACG) (Fig. 2C). The method elucidated finely that no A-tRNA repertoires are in the translating ribosome. On the other hand, the method cannot be applicable to the other wobble tRNAs, mostly G, as is encoded in the genome and mature tRNAs are just keep wobble position G to decode both xxU and xxC. Consequently, other aspects concerning wobble interaction is rely on the compiled existing literature (Supplementary Figure S1).

**Figure 3.**
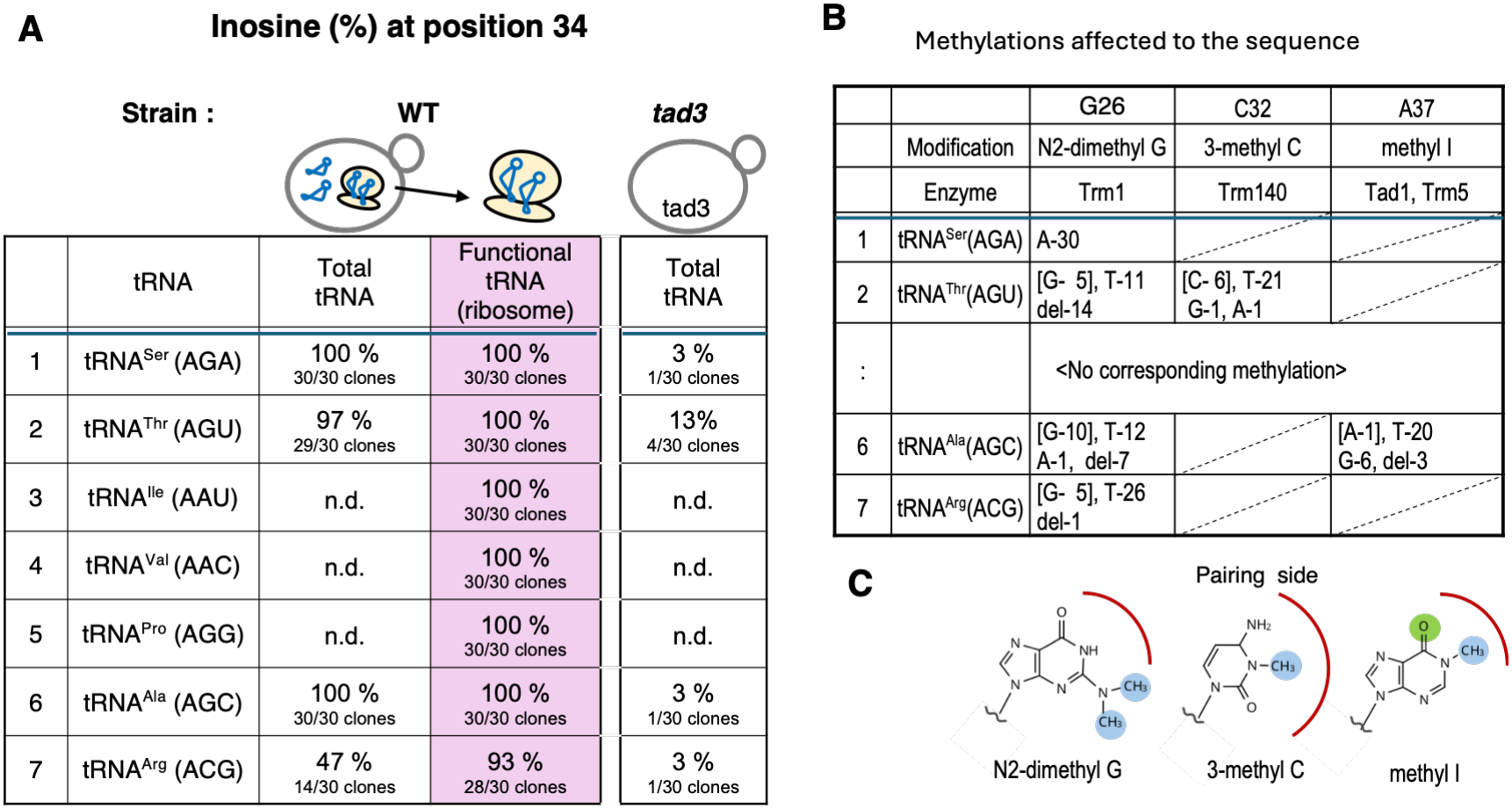
**A.**Results of nucleotide sequence analysis of i-tRNA clones. All percentages are ratio of i-tRNAs among 30 clones analyzed. Total tRNAs show control that might include precursor tRNAs. Functional i-tRNAs are analysis result of tRNA fractions from the ribosome of WT strain. The *tad3* strain shows total tRNAs analysis result from the strain. N.d.: not determined. **B**. i-tRNA modifications manifested as mutation-like base changes in functional i-tRNAs analyses. Base alterations were identified in four i-tRNAs. The second row indicates the corresponding methylation, while the third row shows the modification enzyme. Each cell lists the detected base and the number of the times it appeared among the 30 clones. When the detected base is identical as the original base, it is indicated within square brackets. tRNA^Ala^(AGC) is modified to methyl inosine by both Tad1 and Trm5. Three of i-tRNAs no.3 to no.5 did not show mutation-like base change, and corresponding methylation are not indicated. **C**. The methylation is shown on the bases, G, C and I, respectively, with their pairing side shown in red

### Methylations sensed by the analysis method

In sequencing of the tRNAs, mutation-like base difference with tRNA genes were observed in three positions, at G26 of tRNA^Ser^(AGA), tRNA^Thr^(AGU), tRNA^Ala^(AGC), tRNA^Arg^(ACG), at C32 of tRNA^Thr^(AGU), and at A37 of tRNA^Arg^(ACG). Fig. 3B presents results concerning the functional mode of tRNA repertoires from the ribosome, corresponding to the central column of Fig. 3A (pink colored). They are all relate to methylation of bases in base pairing side (Fig.3B, 3C) (Modomics) (Supplementary Figure S2) [24][25], modified by Trm1[26][27], Trm140 and Trm5[28], respectively. The four omitted i-tRNAs in Fig. 3B are not the substrates of the methylations.

Methylation of G26 was observed in four out of the seven i-tRNA repertoires. Among them, G26 of tRNA^Ser^(AGA) was replaced by A in 100%, while G26 of the other three i-tRNAs were read as various bases including instances of deletion. In tRNA^Thr^(AGU), not a few of G26 mutation-like base deletion were accompanied by deletion at position 25. Methylation at G26 of tRNAs is catalyzed by Trm1. Trm1 methylation was reported to result in either mono-methylation or di-methylation. Thus, the result raises an interesting possibility of di- and mono-methylation difference between tRNA^Ser^(AGA) and the other three i-tRNAs. The three i-tRNAs may be mono-methylated at G26. Although our analysis method cannot reveal further details, however, the explanation for assigning di-methylation in the four tRNAs is not found in Modomics (Supplementary Figure S2). The other reports on Trm1 not clearly mentioned difference among cytosolic tRNAs as substrates, but a few mentioned that context sequences of the G26 affect to the reaction [27]. Under accelerating reverse transcription reaction, the modified RNA bases of stable conformation are thought to pair with appropriate bases, as exemplified by inosine case. Conversely, methylated RNA bases of unstable conformation are thought to lead to various paring or deletion.

The 3-methyl modified C32 of tRNA^Thr^(AGU) was read as various bases. Six out of 30 clones were read as original C base, probably showing non-modified C. Methyl-inosine modification of A37 of tRNA^Ala^(AGC) was also read as various bases including one original A base. This modification is unique as the base has changed from A to I, by editing but in position37, out of anticodon. The base change was catalyzed by Tad1[28], non-essential enzyme, and it occur only in A37 of tRNA^Ala^(AGC). In addition, the base has methylated in base pairing side, indicating unstable conformation.

### i-tRNAs for codon recognition in the decoding

It has been assumed that if a tRNA exists that can form perfect Watson-Click pairing with a given codon, it will be used preferentially for the codon. However, the inosine ratio results clearly demonstrated that A-tRNAs were not in use even it perfectly complementary to the codon. Despite that A-tRNAs are encoded in genes, but they serve as precursors to i-tRNAs. In fact, the result is consistent with earlier findings regarding codon-anticodon pairing observed before genome era. It should be explained from the genome to reach to the codon recognition in coordination. regarding i-tRNAs, the difference of “tRNA gene repertoire” and “tRNA repertoire” are just A to I conversion, remaining the same repertoire numbers.

To avoid confusion, Figure 4A focuses on the relationship between codons and anticodons associated with i-tRNA related wobble, since only that aspect can be directly discussed based on the results. In Fig. 4A, codons and anticodon portions of the tRNAs are depicted [29]. From left to right, RNA codon, amino acid, anticodon, and tDNA (tRNA gene) are placed. In the rightmost column, tDNA shows anticodons of tRNA genes described as t-xxx (x means any DNA base) encoded in *S. cerevisiae* genome. For the seven t-Axx tDNA of A-tRNA genes, no xx-sharing t-Gxx tDNAs exist, which is indicated by a dash. The dash in the last row indicates absence of t-TCG tDNA which makes Watson-Click base pair with the CGA codon. Third column anticodons are derived from tDNA anticodon in the fourth column as corresponding t-Inn (n means any RNA base) i-tRNAs, based on the results obtained in this study. As there is no t-Ann in the third column to recognize nnU, third column Anticodon t-Inn are to recognize codons nnU and nnC. At least in *S. cerevisiae*, wobble I mostly recognizes U and C. Only exceptionally, A of CGA is paired with inosine by A-I wobble pairing. Although inosine is historically described that can be pair with U, C, and A. It should be considered under supplied tRNA repertoires in each organism. In *S. cerevisiae*, no supply of t-TAG tDNA would make possible t-ICG to recognize the CGA codon, even in inefficient. Similar t-Inn pairing to three bases is retained in prokaryotes, such as, *E. coli*, but is the only i-tRNA in the organism [30].

**Figure 4.**
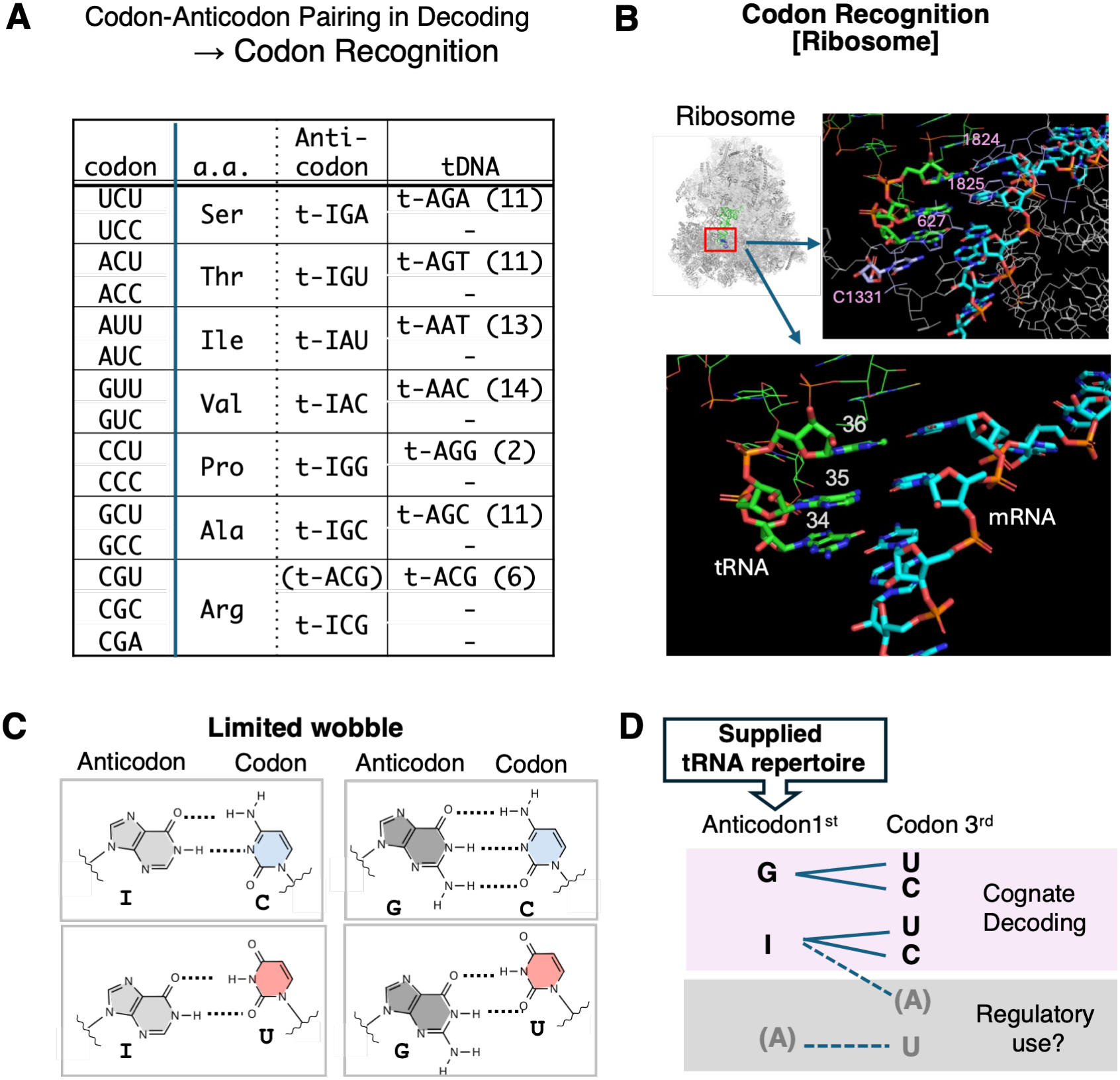
**A.** The table shows i-tRNA related codon recognition. From left to right, the columns represent RNA codons, their coding amino acids, corresponding tRNA’s anticodons, and their genomic anticodon in this order. The table includes the results of codon-anticodon pairing based on the i-tRNA analysis. The rightmost column, tDNA, shows each i-tRNA gene’s anticodon sequence as t-xxx, and their numbers in the genome are shown in parentheses. The dash shows no corresponding tRNA anticodon to the leftmost codon. From the results, tRNA’s anticodons are edited to I shown in anticodon column. The codons, nnU and nnC, in the first column encoding a.a. in the second column, are recognized by i-tRNA anticodon shown in the third column. For Arg, anticodon t-ACG is also shown that might recognize either of three codons in some way. **B**. Images of codon-anticodon pairing within the ribosome. They show mRNA codon and tRNA anticodon interaction (created from PDB 8G5Z by PyMOLl software) with important ribosomal RNA bases in the decoding center (626, 1331, 1824, and 1825 of 40S rRNA (human numbering)). These are omitted in the lower panel. tRNA: green with color by element, mRNA: cyan with color by element, rRNA base: gray, indicated rRNA base: lightblue. **C**. RNA base pairing by hydrogen bonds utilized for limited wobble pairing in codon recognition. I-C and I-U pairings are analogous to G-C and G-U pairings, respectively. **D**. Decoding by wobble I and G within tRNA repertoires. The solid line shows cognate decoding pairs, and dotted line shows probable regulatory use of the decoding pairs.

## Discussion

To explain the decoding situation well under the result, structure of codon-anticodon pairing in the ribosome is depicted (Fig. 4B, created from PDB:8G5Z). It should clarify the difference between codon-anticodon interaction in decoding, and RNA-RNA duplex stated previously. In the reverse transcription in the assay, RNA information is read as a series of ribonucleoside chain similarly in DNA sequencing, and the reaction was proceeded with deoxyribonucleotide mixture, dNTPs, same nucleotides with DNA. Therefore, the base pairing is defined through hydrogen bonds between bases and supplied deoxynucleotides, and there must be stacking forth to proceed the reaction. The reason why I is read as G in sequencing is that reverse transcriptase incorporates C as pairing base to I. On the other hand, in the decoding, codons of mRNA are presented for decoding in a special path in the ribosome, in a manner, three bases of codons are distinguished by the bending of mRNA placed in the path (Fig. 4B) [31][32]. It is the codon recognition that the adaptor molecule tRNAs do at the decoding center.

In the decoding center of the ribosome, mRNA and tRNA form so-called mini-helix-like structure of three base pairs, and conserved small ribosomal RNA bases, A1824, A1825, and G627 (human numbering) (A1755, A1756, and G577 in *S. cerevisiae*) make contact with both mRNA codon and tRNA anticodon, but have less contact with pairing bases at wobble position. At the turn edge of tRNA, position 34 base is stacked, not with the tRNA base, but by C1331 small rRNA base (human, C1274 or C1273 of *S. cerevisiae*) (Fig. 4B upper left). The stacking is not constrained by the backbone, and the stacking interaction changes during the complex decoding steps. It appears that the position readily allows to change pairing geometry of i-tRNA anticodons to fit both nnC and nnU, as originally explained by Crick without structural work, although tautomerism may contribute to the recognition. Although wobble pairing might remind I-related pairing, G-related paring plays broader role, as I is used only in i-tRNAs but G is used both in tRNAs and mRNAs (Supplementary Figure S1). The I-U pairing via hydrogen bonds is analogous to G-U pairing that is observed in tRNA stem regions and various RNA interaction (Fig. 4C). The wobble position G can pair with both C and U. Incentive 3D structural studies provided detailed information about decoding [33][16][34], however, many of them used prokaryotic or archaeal ribosome, and often heterogeneous combination of tRNAs. They are surely informative, but when considered tRNAs and the ribosomes originality in organisms and combination, the result of inosine tRNA usage in this study has different way of observation starting from *in vivo*.

In this study, seven i-tRNAs were confirmed to be functional form, and original A34 containing A-tRNAs are the precursors. Inevitably, i-tRNAs are basically dual-decoders of nnC and nnU codons where nn parts pair with anticodon by Watson-Crick pairing. This is a big deviation from the thought that A-tRNAs from its genomic counterparts are to read xxU codons. If the tRNA gene repertoire defines the codon-anticodon pairing based on Watson-Crick type pairing, original A34 containing tRNAs would be preferred for xxU codon. It is evident that the decoding center environment is another significant factor for anticodon selection for the codon. As for nnC and nnU codons, other than i-tRNAs, G34 containing tRNAs are to recognize (supplementary Figure S1). Thus, anticodon first position 34 is G or I for nnU and nnC in *S. cerevisiae*, and in many organisms, either eukaryotes or prokaryotes. In a narrow sense, limited wobble is pairings of nnC and nnU with G34 or structurally similar I34, attributed by anticodon position effect in the ribosome (Fig 4C). Why is adenine not used in the anticodon first position, even though it is encoded in the genome? Is it simply because I is preferentially used, or adenine is inherently not suitable for the position? Among the four of RNA bases and inosine, adenine does not have carbonyl group. It may make difficult for adenine to take definitive conformation for interaction at the position. As the methylation of bases at base-pairing sides affected to the selection of various nucleosides, fixed conformation would be preferable for decoding. Though the term “codon-anticodon pairing” is commonly used, the asymmetric usage is remarkable for adenine. While all four RNA bases are used for codons, tRNAs specifically restricts adenine usage at anticodon 1^st^ position. The efficient functionality of Tad2/Tad3 complex should be one of important factor for I to work the way. What selected G or I for the limited wobble of tRNA side in the organism may have been linked the coordinately working with the ribosome, or it could be by chance during evolution.

At least, i-tRNAs should be described cognate for corresponding nnU and nnC codons in *S. cerevisiae* (Fig. 4D). Similarly, t-Gnn anticodon tRNAs should be cognate for corresponding nnU and nnC codons, although they are not experimented in this article, i-tRNAs results support the relationship. Regarding the relationship of tRNAs involved in A-I wobble, it would wait for appropriate term other than cognate. Whether the tRNAs which share non-wobble position bases can be crossed to recognize codons is a left question. As tRNA expression and modification states would be rather readily changed by experimental conditions to change functional efficiency, it is hard to answer. However, codon recognition by cognate tRNAs would be far preferable in general conditions. Many complex modifications of U at anticodon first position are known, regardless wobble use or not [4], which may affect codon discrimination. It should be in mind that most of tRNA modification enzymes are non-essential. The word “codon optimality” is used to describe preferred usage of the codon in an organism, however, it should be considered carefully. What that really means appears to depend on the organism’s genetic system, such as, tRNA usage, possible regulatory use, and GC content.

Considering the results of i-tRNA ratios and previous reports, Tad2/Tad3 enzyme is very efficient to edit the wobble position A. Only tRNA^Arg^(ICG) is comparatively slow to be edited, being left to be observed as the A-tRNA. The ratio is rather deviated from our previous report, it is probably due to the growth condition changed to suit for the analysis in this article. Therefore, the study of functional tRNAs in the ribosome was of importance. The tRNA^Arg^(ICG) is unique to decode CGC, CGU and CGA in *S. cerevisiae* [10]. It implies that I can be pair with A. The CGA codon is relatively rare in *S. cerevisiae*, and the decoding of the CGA by tRNA^Arg^(ICG) is very slow. The slow CGA codon decoding appears to have special function to be retained through molecular evolution. The inefficiently translated CGA codon is used in many investigations as a tool to reveal translational control [35][36][37][17][37]. The type of CGA codon-ICG anticodon pairing, called I-A wobble, is observed some of prokaryotes, such as *Escherichia coli*, and the ICG containing tRNAs are the only i-tRNA in the organism [30]. A key point regarding the I-A wobble in *S. cerevisiae* is that it strongly suggests supplied tRNA repertoire defines codon-anticodon pairing. *S. cerevisiae* genome lacks tRNA^Arg^(TCG) that pair completely with CGA. It would make tRNA^Arg^(ICG) possible to pair with CGA, though there might be additional any other preferential reason. Among the six tRNA^Arg^(ACG) genes, two allele variations are observed [17]. Whether it related to the irregular use of A-I is yet to be clarified.

Fig. 4A shows only i-tRNA related portion of codon-anticodon relationship, which is excerpted from Supplementary Figure S1. The tRNA^Pro^ has two iso-acceptor tRNAs, tRNA^Pro^(IGG) and tRNA^Pro^(UGG) for the four of proline codons. The two iso-acceptors are thought to cognate to two of each codon, i.e. tRNA^Pro^(IGG) for CCU and CCC codons, and tRNA^Pro^(UGG) for CCA and CCG codons, that might rely on wobble position U modification. In tRNA^Pro^ i-tRNA analysis, probable contamination of anticodon TGG was observed. Compared to the other iso-acceptors, tRNA^Pro^ iso-acceptor sequences show higher homology, giving reason to be contaminated. In Modomics, no anticodon t-IGG tRNA is listed, and the anticodon for tRNA^Pro^ is “NGG”, where N means unknown modified U (Supplementary Figure S2). It is intriguing to see the iso-acceptors might be a remnant of delayed evolution to establish differential codon recognition.

Extensive database resources, such as, GtDNAdb, tRNADB-CE [38], Modomics, and *Saccharomyces* genome database (SGD) are valuable for proceedings research. Interestingly, this research started from the question, what is an explanation for wobble inosine usage originated from the tRNA genome anticodon listed in GtDNAdb. That experimentally resulted to reveal wobble I usage. In extra results, some of methylation status of base-pairing side of RNA bases were sensed by the analysis to raise a new query about modification status of a specific position. Back to *tad3* mutant strain used effectively [17] which is nkp2 knockout, a byproduct of non-essential gene knockout project by *S. cerevisiae* society. Tad3 gene and Nkp2 gene are aligned tail-to-tail in the *S. cerevisiae* genome. Hereafter, left to solve questions are answered by carefully thought experiments on effective use of wealth of information.

## Materials and Methods

### *S. cerevisiae* strains

BY4727 (WT): *MATα his3Δ200 leu2Δ200 lys2Δ200 met15Δ0 trp1Δ63 ura3Δ0* Y352*(tad3*), YKO*α* Δnkp2: *MATα alpha Δnkp2 his3Δ200 leu2Δ200 lys2Δ200 ura3Δ0 tad3-1*(Δ1081T Δ1093G), (Open Biosystems)

### tRNA preparation

The cell culture grown in synthetic complete (Formedium) liquid medium was collected, suspended with P buffer (25mM Tris-HCl pH7.2, 50mM KCl, 5mM MgCl2, 5mM 2-mercaptethanol), and disrupted with glass beads by Fastprep-24 (MP-Biochemicals) to obtain lysate. The lysate was centrifuged, and the supernatant was applied for sucrose cushion ultracentrifuge (15% sucrose), using CS120FNX (Hitachi) with S55A2 rotor at 201,000g for 50min to obtain ribosome fraction pellet. The pellet was dissolved with P buffer, and the sample was prepared to low Mg^2+^ concentration for RNA purification. The solution was treated with DNase and applied for small RNA purification by RNA clean & Concentrator-25 (Zymo Research). For control and tad3 control preparation, RNA was prepared by hot phenol method. The obtained RNA fraction was treated with DNase and applied for small RNA preparation described above.

### Reverse transcription and sequencing

The small RNAs were reverse transcribed by ReverTra Ace (Toyobo) based on M-MLV RTase with each i-tRNA specific RT-primers, and amplified by high-fidelity PCR using Phusion (NEB) with primers for each i-tRNAs, and cloned into vector using BamHI/SalI restriction enzymes. To ensure the independence of the clones, four or more independent reactions were performed following the RT-PCR step. The obtained clones were applied for sequencing with Big-dye sequence kit (Applied biosystems), and ordered for sequencer analysis to Fasmac.

## Abbreviation

i-tRNA: tRNA with inosine at anticodon position 34

## Primers

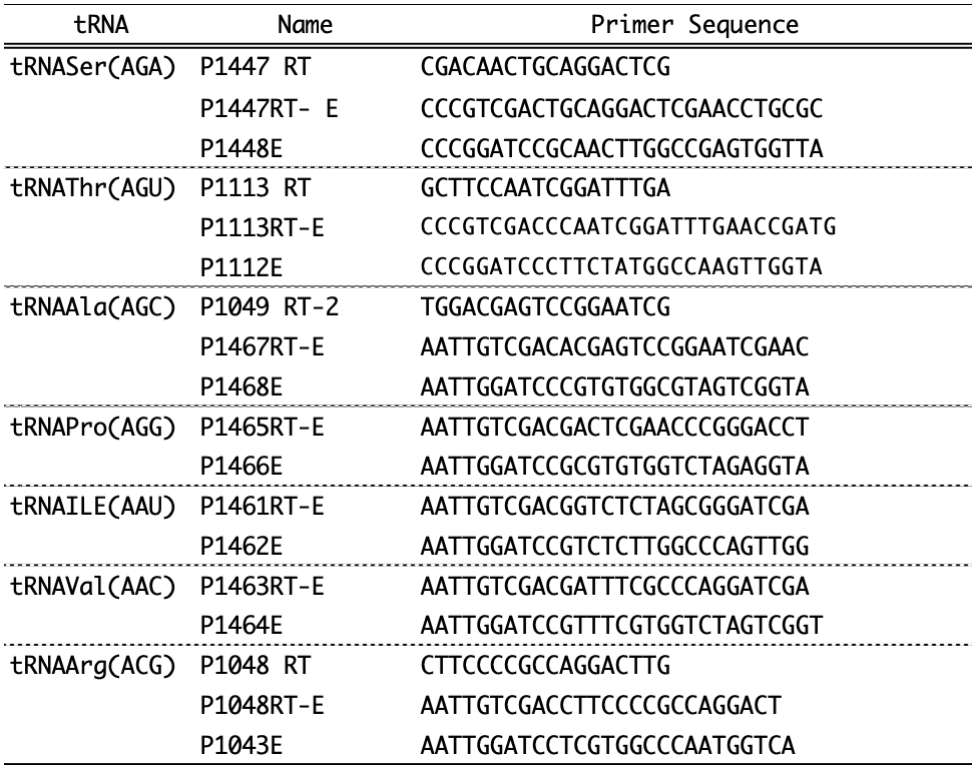

## Acknowledgement

I (Miki Wada) thank GSFS the University of Tokyo, for treating me as a guest scientist.

## Supplementary Materials

Figure S1 and S2

They are to be attached upon publication.

Figure S1 reference; preprint, https://www.preprints.org/manuscript/202312.2074/v1

